# HeveaDB V2: An Integrated Multi-omics Database for Rubber Tree with HeveaMind-Powered Intelligence

**DOI:** 10.64898/2026.12.05.771561

**Authors:** Chaochao Li, Dong Xu, Jing Gao, Xiaobo Wang, Xiangnian Su, Ting Hou, Yongfeng Zhou, Han Cheng

**Affiliations:** State Key Laboratory for Tropical Crop Breeding, Ministry of Agriculture and Rural Affairs Key Laboratory of Biology and Genetic Resources of Rubber Tree, Rubber Research Institute, Chinese Academy of Tropical Agricultural Sciences, Haikou, China; State Key Laboratory for Tropical Crop Breeding, Tropical Crops Genetic Resources Institute, Chinese Academy of Tropical Agricultural Sciences, Haikou, 571101, China; State Key Laboratory for Tropical Crop Breeding, Shenzhen Branch, Guangdong Laboratory of Lingnan Modern Agriculture, Key Laboratory of Synthetic Biology, Ministry of Agriculture and Rural Affairs, Agricultural Genomics Institute at Shenzhen, Chinese Academy of Agricultural Sciences, Shenzhen, 518000, China

**Keywords:** *Hevea brasiliensis*, rubber tree, multi-omics database, large language model, AI

## Abstract

The rubber tree (*Hevea brasiliensis*), as the primary source of natural rubber (NR), holds a significant economic significance. Rubber tree genomic, transcriptomic, and metabolomic data are distributed across repositories, making it difficult to connect biological observations with evidence from the literature. We developed HeveaDB V2, an integrated database that combines these resources with *HeveaMind*, a language model adapted to rubber tree biology and breeding. HeveaDB V2 provides access to eight reference genomes, expression profiles derived from 383 RNA-seq libraries, and abundance data for 391 metabolites. *HeveaMind* was developed through continued pretraining and supervised fine-tuning of Qwen3.8-27B. It uses retrieval-augmented generation to draw on a bilingual literature collection and structured database records when answering research questions. Compared with the base model, *HeveaMind* reduced perplexity on held-out rubber tree text from 7.283 to 5.692 and increased mean ROUGE-L on 1,500 held-out domain questions from 0.2615 to 0.3327. Perplexity on general English text increased after domain adaptation. In a powdery mildew case study, *HeveaMind* supported literature retrieval and identification of relevant transcriptome datasets. A comparison of resistant and susceptible cultivars at 12h identified 52 deferentially expressed genes, and co-expression queries retrieved partners for two selected genes. By linking literature with multiomics data retrieval and analysis, HeveaDB V2 helps researchers prioritize candidate genes for experimental follow-up. The HeveaDB V2 and *HeveaMind* are accessible at http://hevea.catas.cn/.

## Introduction

The rubber tree (*Hevea brasiliensis*) is an important tropical cash crop and the primary commercial source of natural rubber. Natural rubber is indispensable in the manufacture of tires and medical devices and has numerous other industrial applications (King-Smith et al., 2025; Wang et al., 2023). Advances in sequencing and analytical methods have expanded rubber tree molecular research from whole-genome sequencing and bulk RNA sequencing to high-quality genome assembly and chromosome structure analysis using long-read sequencing and Hi-C, and more recently to high-resolution approaches such as single-cell transcriptomics (Li et al., 2025a; Tang et al., 2016; Zhang et al., 2026). These advances have generated substantial data resources for rubber tree molecular biology. Among the genomic-source sequencing runs indexed in HeveaDB V2, 778 were annotated as H. brasiliensis and had recorded release dates of 2021 or later. Of these, 318 (40.9%) were available through the INSDC archives and 460 (59.1%) through the Genome Sequence Archive (GSA) at the National Genomics Data Center (NGDC) (Leinonen et al., 2011; Members and Partners, 2025). Data from different studies are dispersed across repositories and vary in file format, analytical methods, and how results are presented. This makes it difficult to search across datasets, analyze relationships among them, and reuse existing findings. An integrated platform that brings together rubber tree multi-omics data and provides a unified interface for search and visualization would help researchers find and interpret relevant information, supporting functional genomics and molecular breeding in rubber tree.

Drawing on plant genomic and other omics data, researchers have developed bioinformatics databases for specific species or research tasks. These databases support genome browsing, gene function annotation, expression profile queries, genetic marker searches, and germplasm management (Goodstein et al., 2012; Tello-Ruiz et al., 2021; Woodhouse et al., 2021). Crop-specific resources such as OatOmics and BarleyOmics integrate genomic, transcriptomic, and phenotypic data (Li et al., 2025c; Zhao et al., 2025), while WP-MOD provides multi-omics and taxonomic data across woody plant species (Wang et al., 2025). Web interfaces make research data easier to access and use by organizing data into structured categories and providing standardized search interfaces and visualization tools (Diesh et al., 2023; Smedley et al., 2009). For rubber tree research, a database needs to bring data together, support analyses across data types, retrieve information from multiple resources, and help researchers address specific scientific questions. A recent comparative study generated genomic, proteomic, and lipidomic data across the genus *Hevea* (Lau et al., 2025). Conventional databases typically rely on predefined query fields, keywords, or dedicated analysis tools. Users therefore need to understand the underlying data formats and structures to formulate complex queries accurately. Retrieving individual records offers limited support when a question spans several data types, concerns functional relationships among genes, or requires synthesizing findings from the literature to explain a biological observation. More flexible ways to query and explore these resources, together with closer links between structured data and unstructured sources such as the research literature, would help address these needs while preserving consistent data organization and the traceability of results.

Rapid advances in large language models (LLMs) have opened new ways to process bioinformatics data and access specialized knowledge (Jin et al., 2024; Luo et al., 2022). By interpreting natural language in context, identifying semantic relationships, and generating text, LLMs can turn researchers’ questions into focused retrieval tasks and synthesize information from multiple sources (Asai et al., 2024; Nakano et al., 2021). DeepPGDB applies LLMs to plant genomic data, allowing users to retrieve sequences, gene annotations, and expression profiles through natural-language queries (Li et al., 2025b). Large general-purpose models may have limited knowledge of individual species, which constrains their usefulness for interpreting gene functions and omics data or finding relevant literature. Commercial models also typically incur recurring API costs, and their use may be constrained by data privacy requirements and service access restrictions. Smaller open-source models offer more flexible deployment options and can cost less to run and maintain. With local hosting and appropriate access controls, they can reduce the need to send research data to external services and help protect data privacy (Meddeb et al., 2025; Wiest et al., 2024).

For specialized research, continued pretraining and supervised fine-tuning on domain-specific data can improve a smaller model’s ability to handle technical terminology, use domain knowledge, and perform relevant tasks. Retrieval-augmented generation (RAG) can further ground model responses in evidence retrieved from specialized literature and databases, making the information easier to trace to its sources (Gururangan et al., 2020; Lewis et al., 2020; Tran et al., 2024). Combining these methods with local deployment offers a practical way to build affordable, customizable language models for specialized research while retaining control over how research data are accessed and shared.

In this study, we upgraded Hevea Database (Cheng, 2020), an existing multi-omics database for rubber tree, to HeveaDB V2 and adapted Qwen3.8-27B to develop *HeveaMind*, a large language model tailored to rubber tree research. HeveaDB integrates genomic and other omics resources, including gene function annotations, transcriptomic expression data, gene association networks, and germplasm records. Researchers can browse genomes, retrieve sequences, look up gene functions, visualize expression profiles, and perform sequence similarity searches through a single interface. *HeveaMind* draws on specialized rubber tree resources to answer research questions in natural language, retrieve relevant evidence, and help users interpret the information returned. By integrating *HeveaMind* with the database, HeveaDB V2 gives researchers access to the same resources through structured queries and natural language questions. The platform makes these resources easier to find and use for studies of molecular function, analyses of traits of interest, and germplasm evaluation.

## Results

### Construction of a Rubber Tree Domain Knowledge Corpus

To develop *HeveaMind*, a large language model for rubber tree research, we assembled a training corpus from scientific literature, germplasm records, and gene expression data. The literature collection comprised 31,285 PDF documents, of which 82.0% were in English and 18.0% were in Chinese. The documents were parsed with MinerU and converted to Markdown. The germplasm collection contained 3,868 records, and the gene expression data covered 111 biological conditions (Fig. 1A).

**Fig. 1.**
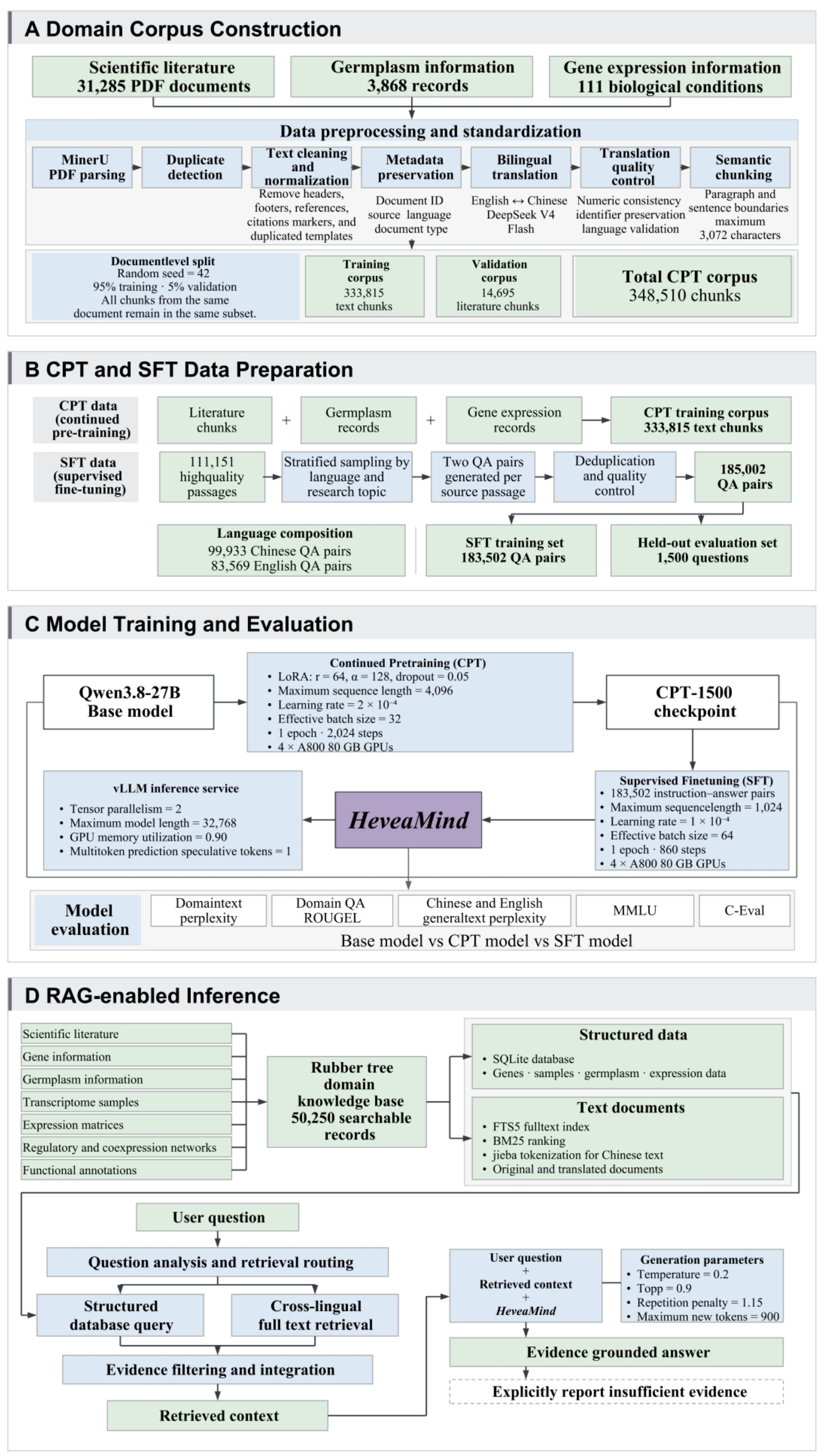
Corpus construction, model training and retrieval workflow for HeveaMind. **A** The rubber tree corpus was assembled from 31,285 scientific documents, 3,868 germplasm records, and gene expression profiles for 111 biological conditions. Source documents were split before chunking to keep passages from the same document in one partition, yielding 333,815 training chunks and 14,695 validation chunks. **B** The training corpus was used for continued pretraining (CPT). Question – answer (QA) generation from 111,151 literature passages sampled by language and topic, followed by deduplication and quality control, yielded 183,502 QA pairs for supervised fine-tuning (SFT) and 1,500 held-out evaluation questions. **C** Qwen3.8-27B was adapted by low-rank adaptation (LoRA) in both training stages. The checkpoint at CPT step 1,500 was used to initialize SFT. The base, CPT, and SFT models were evaluated on domain text, domain QA, and general language benchmarks. **D** The retrieval-augmented generation (RAG) workflow routes questions to structured database queries or cross-lingual full-text searches across a knowledge base of 50,250 searchable records. HeveaMind generates answers from the retrieved evidence and reports when that evidence is insufficient.

The parsed literature was cleaned and divided into chunks. We split the corpus at the source document level and reserved 5% of documents for validation so that chunks from the same document did not appear in both sets. Each entry retained its text and metadata on provenance, language, document type, and dataset assignment. The final corpus for continued pretraining (CPT) contained 348,510 chunks, with 333,815 for training and 14,695 for validation (Fig. 1A). Literature accounted for 290,676 chunks (87.1% of the training set). Journal articles were the largest document category, contributing 230,512 chunks (69.1% of the training set). The remaining literature consisted mainly of conference papers, reports, and theses. Gene expression data contributed 35,578 chunks (10.7%), primarily describing experimental designs, sample comparisons, and expression profiles. Cultivar records contributed 7,561 chunks (2.3%). The training set contained 313,451 English chunks (93.9%) and 20,364 Chinese chunks (6.1%).

For supervised fine-tuning (SFT), we selected 111,151 passages from high-quality literature in the CPT training set to construct question-answer (QA) pairs. Sampling was stratified by language and research topic, with higher sampling fractions for less represented topics and for Chinese-language material. All literature topics were represented. We used the DeepSeek V4 Flash API to generate two QA pairs per source passage. Prompt refinement, deduplication, and quality checks yielded 185,002 QA pairs. We held out 1,500 for independent evaluation and used the remaining 183,502 for SFT. The SFT training set contained 99,933 Chinese QA pairs (54.5%) and 83,569 English QA pairs (45.5%) (Fig. 1B). Topics included rubber industry economics, cultivation and tapping, yield, processing and materials, pests and diseases and their management, ecophysiology and stress responses, rubber biosynthesis and laticifer biology, germplasm and breeding, gene functions and molecular mechanisms, growth and development, tissue culture, genomics, and multi-omics.

### Development and Evaluation of *HeveaMind*

HeveaMind was trained in two stages, starting from Qwen3.8-27B and applying low-rank adaptation (LoRA) for parameter-efficient training in both continued pretraining (CPT) and supervised fine-tuning (SFT) (Fig. 1C). CPT ran for one epoch on 333,815 domain-specific text chunks, totaling 2,024 optimizer steps. Training loss decreased from an initial value of 1.832 to a mean of 1.4557 over the final 20 logged values. The mean training loss across the full run was 1.487. The checkpoint at CPT step 1,500 was then used to initialize SFT, which ran for one epoch on 183,502 domain-specific question–answer (QA) pairs and completed 860 optimizer steps. The mean SFT training loss was 1.3134 over the final 20 logged values and 1.3406 across the full run. Gradient norms remained generally stable during both stages, with no sustained increase. The median and maximum gradient norms were 0.1379 and 0.3952 during CPT and 0.1446 and 0.2241 during SFT. After warm-up, the learning rates reached approximately 2 × 10^−4^ for CPT and 1 × 10^−4^ for SFT, then gradually decayed to near zero according to their schedules (Fig. 2A). SFT evaluation loss decreased from 1.3809 at step 200 to 1.3392 at step 860 and leveled off toward the end of training, consistent with stable optimization under this configuration (Fig. 2B).

**Fig. 2.**
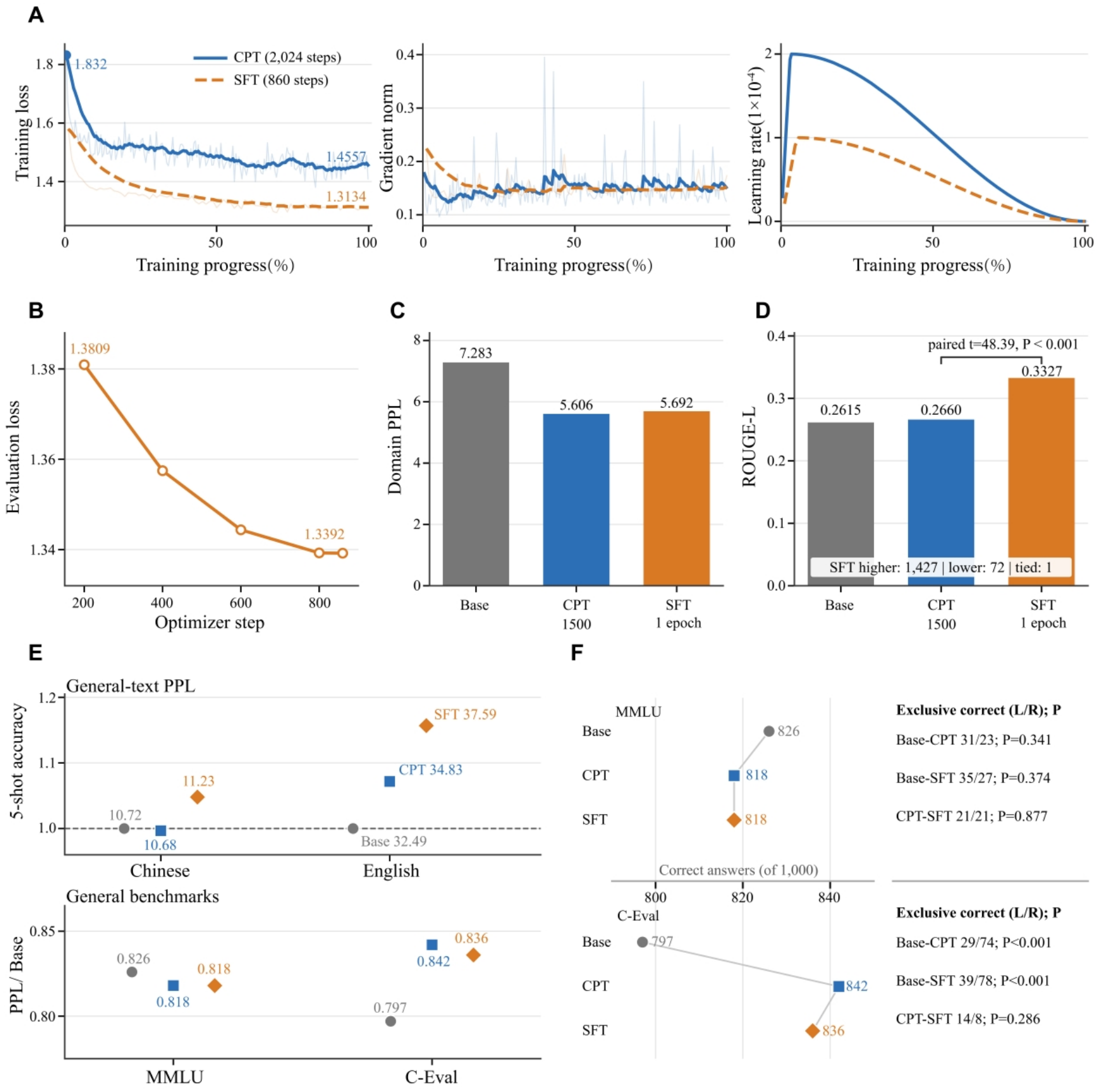
Training dynamics and benchmark performance of HeveaMind. **A** Training loss, gradient norm, and learning rate during CPT (2,024 optimizer steps) and SFT (860 steps), plotted as a percentage of each run completed. Faint curves show the logged loss and gradient norms, and bold curves show their 15-point exponential moving averages. **B** SFT evaluation loss from optimizer step 200 to step 860. **C** Perplexity (PPL) on held-out rubber tree text for the base model, the CPT checkpoint at step 1,500, and the model after one epoch of SFT. **D** Mean ROUGE-L F1 scores on 1,500 held-out domain questions. SFT scored higher than CPT on 1,427 questions, lower on 72, and tied on one (two-sided paired t-test, t = 48.39, P < 0.001). **E** PPL on general Chinese and English text relative to the corresponding base model values (top), and five-shot accuracy on MMLU and C-Eval (bottom, 1,000 questions per benchmark). Labels in the upper plot show absolute PPL values. **F** Correct-answer counts and pairwise comparisons using continuity-corrected McNemar tests. L/R gives the numbers of questions answered correctly only by the first and second model listed, respectively.

To assess the effects of the two training stages, we compared the base model, the CPT checkpoint at step 1,500, and the final SFT model on domain text modeling, domain QA, and general language performance. On held-out rubber tree text, perplexity (PPL) decreased from 7.2826 for the base model to 5.6063 after CPT, a reduction of approximately 23.0%. After SFT, PPL increased by approximately 1.5% relative to the CPT checkpoint but remained 21.8% below the base model value at 5.6919 (Fig. 2C). Thus, CPT improved the model’s fit to rubber tree text, and SFT retained most of that improvement.

We evaluated domain QA using ROUGE-L on a held-out set of 1,500 questions that were excluded from both training and model selection. The base, CPT, and SFT models achieved mean ROUGE-L scores of 0.2615, 0.2660, and 0.3327, respectively. The SFT score was 25.1% higher than the CPT score and 27.2% higher than the base model score (Fig. 2D). In a question-by-question comparison with CPT, SFT scored higher on 1,427 questions, lower on 72, and tied on one. The difference was statistically significant (paired t-test, t = 48.390, P < 0.001), indicating that SFT improved performance on this domain QA evaluation set.

On general Chinese text, PPL was 10.7194 for the base model, 10.6833 after CPT, and 11.2333 after SFT. The final value was approximately 4.79% higher than that of the base model. On general English text, PPL increased from 32.4948 for the base model to 34.8265 after CPT and 37.5898 after SFT, an overall increase of approximately 15.68%. Domain adaptation therefore had a larger effect on perplexity for general English text than for general Chinese text. We evaluated the models in a five-shot setting on MMLU and C-Eval to compare their general knowledge and ability to select correct answers. Accuracy for the base, CPT, and SFT models was 0.8260, 0.8180, and 0.8180 on MMLU and 0.7970, 0.8420, and 0.8360 on C-Eval, respectively (Fig. 2E). Each benchmark contained 1,000 questions, and model responses were paired by question position using the same random seed. On MMLU, the base, CPT, and SFT models answered 826, 818, and 818 questions correctly, respectively. In the comparison between the base and CPT models, 31 questions were answered correctly only by the base model and 23 only by CPT (*X^2^*= 0.91, *P* = 0.341). The corresponding counts for the base and SFT models were 35 and 27 (*X^2^* = 0.79, *P* = 0.374). CPT and SFT each answered 21 questions correctly that the other model missed (*X^2^* = 0.02, *P* = 0.877). On C-Eval, the base, CPT, and SFT models answered 797, 842, and 836 questions correctly, respectively. CPT answered 74 questions correctly that the base model missed, and the base model answered 29 correctly that CPT missed (*X^2^* = 18.80, *P* < 0.001). In the comparison between SFT and the base model, the corresponding counts were 78 and 39 (*X^2^* = 12.34, *P* < 0.001). The counts for CPT and SFT were 14 and 8, respectively (*X^2^* = 1.14, *P* = 0.286). Both adapted models outperformed the base model on C-Eval, and no pairwise difference was statistically significant on MMLU. The CPT and SFT models did not differ significantly on either benchmark (Fig. 2F).

HeveaMind also uses retrieval-augmented generation (RAG) to draw on a rubber tree knowledge base when answering domain-specific questions. The knowledge base contains 50,250 searchable records, including gene expression data, cultivar information, literature abstracts, reference chapters, and sample descriptions. Depending on the question, the system retrieves information through structured database queries or full-text searches. It then passes the retrieved information to the model as context for generating an evidence-based answer. When the available evidence is insufficient, the model is instructed to state what information is missing. Cross-lingual search supplements literature retrieval for questions posed in either Chinese or English (Fig. 1D).

### Demonstration of HeveaMind for Rubber Tree Research

To assess the potential of *HeveaMind* for rubber tree research, we used powdery mildew as a case study. We designed a series of tasks that progressed from domain-specific question answering and the retrieval of candidate resistance factors to transcriptome dataset retrieval, differential expression analysis, and co-expression queries. The case illustrates how HeveaMind can combine retrieval-augmented generation (RAG) with specialized databases to assist research. We first asked HeveaMind to explain rubber tree powdery mildew. Its response described the pathogen, the tissues it primarily infects, and the effects of infection on young leaves and photosynthesis (Fig. 3A).

**Fig. 3.**
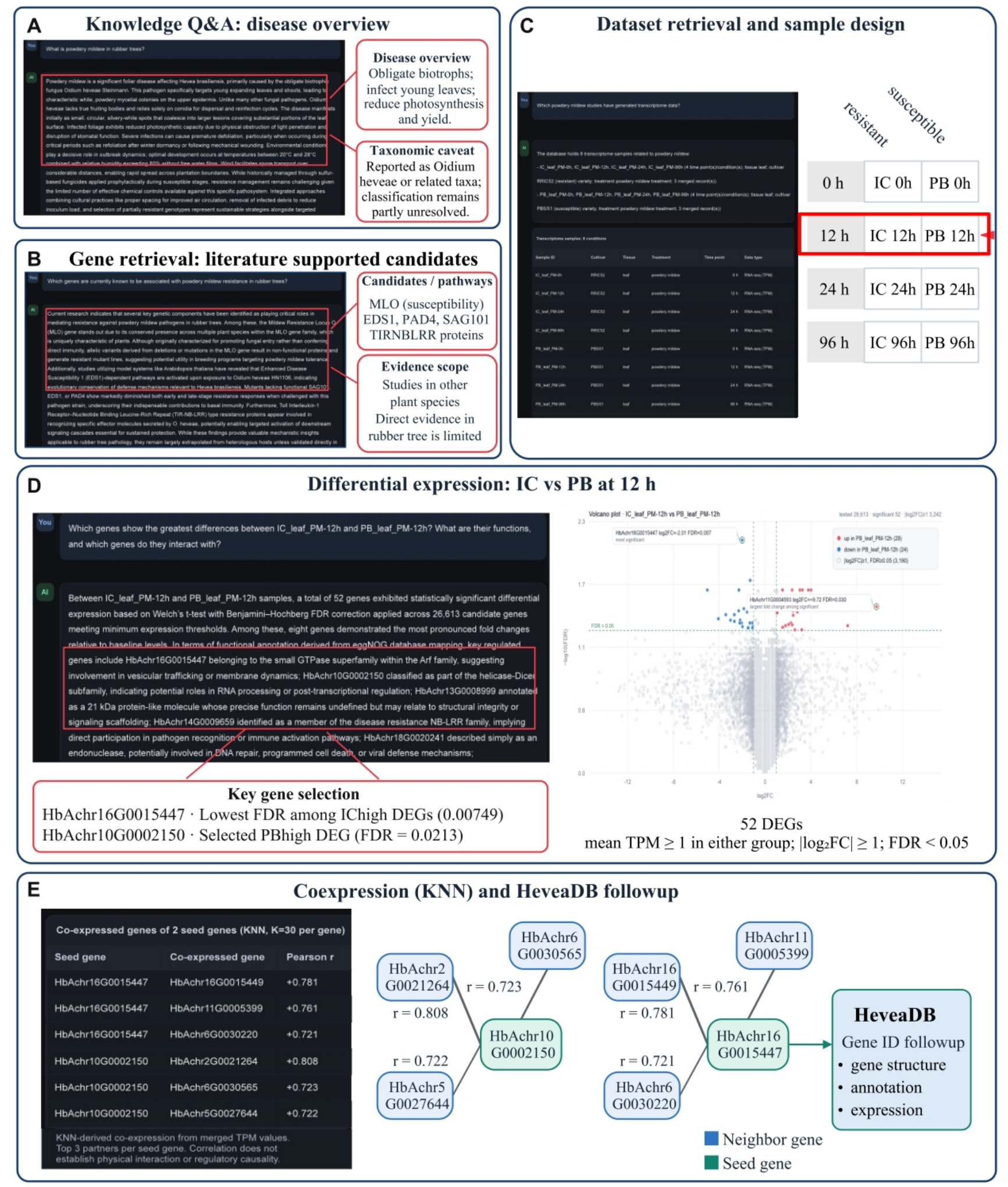
HeveaMind-assisted analysis of powdery mildew responses in rubber tree. **A** An example response summarizes powdery mildew symptoms, infection of young leaves, effects on photosynthesis, and uncertainty in pathogen classification. **B** Literature retrieval identifies candidate resistance factors and immune pathways from cross-species studies. Their roles in rubber tree require direct validation. **C** Leaf RNA-seq data were retrieved for resistant RRIC52 (IC) and susceptible PB5/51 (PB) at 0, 12, 24, and 96 h after powdery mildew treatment, with three biological replicates per cultivar and time point. The 12 h comparison is outlined in red. **D** The volcano plot shows differential expression at 12 h, with log_2_fold change calculated as PB relative to IC. Genes with a mean expression of at least 1 transcript per million (TPM) in either group were tested using two-sided Welch’s t-tests with Benjamini–Hochberg correction. Of 26,613 genes tested, 52 met the thresholds of |log_2_fold change| ≥ 1 and false discovery rate (FDR) < 0.05. Red and blue points indicate genes with higher expression in PB (28 genes) and IC (24 genes), respectively. **E** A k-nearest-neighbor (KNN) query shows the three highest-ranked co-expression partners for each of two seed genes, HbAchr10G0002150 and HbAchr16G0015447. Edges are labeled with Pearson correlation coefficients. Gene identifiers link to structure, annotation, and expression records in HeveaDB.

We then asked which genes have been associated with powdery mildew resistance. Drawing on studies in other plant species, HeveaMind discussed the association between MLO and susceptibility and highlighted EDS1, PAD4, SAG101, and TIR-NB-LRR proteins in the context of plant defense. The response drew primarily on evidence from other species, and the relevance of these defense findings to rubber tree requires direct functional validation (Fig. 3B). When asked which rubber tree transcriptome datasets were available for powdery mildew research, the system retrieved leaf RNA-seq data for eight cultivar–time point combinations. These covered the resistant cultivar RRIC52 (sample prefix IC) and the susceptible cultivar PB5/51 (sample prefix PB) at 0, 12, 24, and 96 h in the powdery mildew experiment. Each combination contained three biological replicates, giving a total of 24 sequencing libraries (Fig. 3C). The query identified the cultivars, sampling times, and sample groups available for comparison. We then selected IC_leaf_PM-12h and PB_leaf_PM-12h for differential expression analysis, with three biological replicates per group. The expression matrix contained 38,647 genes. After excluding 12,034 genes with a mean expression below 1 transcript per million (TPM) in both groups, we tested the remaining 26,613 genes using two-sided Welch’s t-tests with Benjamini–Hochberg correction. With log_2_fold change calculated for PB relative to IC, 52 genes met the thresholds of |log_2_fold change| ≧ 1 and a false discovery rate (FDR) < 0.05. At 12 h, 28 of these genes had higher expression in PB and 24 had higher expression in IC (Fig. 3D). Baseline differences between the cultivars and their responses to treatment could both contribute to this pattern. Among the differentially expressed genes, we selected HbAchr16G0015447, which had the lowest FDR among the genes with higher expression in IC (0.00749), and HbAchr10G0002150, which had higher expression in PB (FDR = 0.0213), for co-expression analysis.

We next used HeveaMind to retrieve co-expression partners for the two selected genes and their Pearson correlation coefficients (Fig. 3E). The three highest-ranked partners of HbAchr16G0015447 were HbAchr16G0015449, HbAchr11G0005399, and HbAchr6G0030220, with Pearson r values of 0.781, 0.761, and 0.721, respectively. For HbAchr10G0002150, the three partners were HbAchr2G0021264, HbAchr6G0030565, and HbAchr5G0027644, with r values of 0.808, 0.723, and 0.722, respectively. Researchers can then use the gene identifiers to look up gene structures, functional annotations, and expression profiles in HeveaDB. These correlations describe associations between expression profiles. Direct regulation and physical interaction require independent evidence.

This case illustrates how *HeveaMind* can support a sequence of research tasks, from answering domain-specific questions and summarizing evidence from the literature to retrieving relevant datasets, identifying differentially expressed genes, and querying co-expression partners. Researchers can follow up on these results in HeveaDB and use them to prioritize candidates for molecular and genetic experiments.

### Overview and Functionalities of HeveaDB V2

HeveaDB V2 is an integrated database platform for research on rubber-producing plants. It comprises six modules: Genomics, Transcriptomics, Metabolome, AI and Network, Tools, and Download (Fig. 4). The Genomics, Transcriptomics, and Metabolome modules provide data for studying these plants at the genomic, transcriptomic, and metabolic levels. AI and Network links information across genes and omics layers to support the exploration of molecular associations. Tools provides bioinformatics utilities, and Download provides access to datasets and files. Together, these modules allow researchers to query omics data, explore associations, and obtain data for further analysis.

**Fig. 4.**
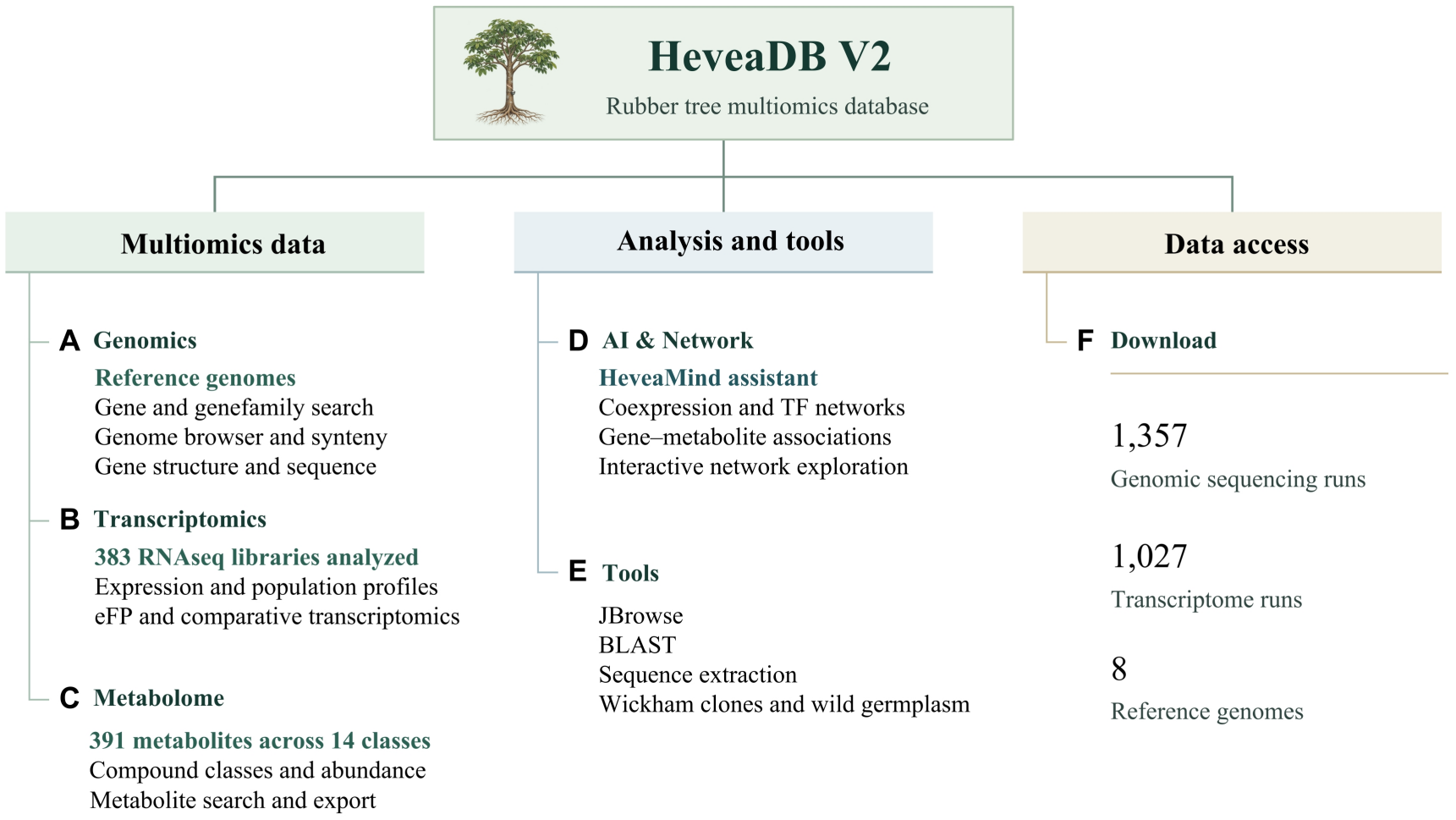
Multi-omics resources and tools in HeveaDB V2. **A** Genomics provides reference genomes, gene and gene-family searches, genome browsing, synteny visualization, and access to gene structures and sequences. **B** Transcriptomics incorporates expression data from 383 analyzed RNA-seq libraries and supports expression and population profiling, electronic fluorescent pictograph (eFP) visualization, and comparative transcriptomics. **C** Metabolome provides searchable and downloadable abundance data for 391 metabolites across 14 compound classes. **D** AI and Network integrates the HeveaMind assistant with interactive views of gene co-expression networks, transcription factor networks, and gene–metabolite associations. **E** Tools provides access to JBrowse, BLAST, sequence extraction, and records for Wickham clones and wild germplasm. **F** Download provides access to eight reference genomes and associated annotations and indexes 1,357 genomic sequencing runs and 1,027 transcriptome sequencing runs.

The Genomics module provides reference genomes and gene annotations for rubber-producing plants. Users can query and visualize gene structures, chromosomal locations, and sequence features. The Transcriptomics module integrates data from different tissues, developmental stages, and treatment conditions, allowing users to retrieve and compare expression profiles for genes of interest. The Metabolome module allows users to look up metabolites and compare their abundances across tissue samples. These three modules organize data by molecular level, providing complementary resources for investigating the biology of rubber-producing plants (Fig. 4A-C).

The AI and Network module displays associations between genes and between genes and metabolites. By linking these associations to the underlying omics data, HeveaDB V2 lets users start with a query at one molecular level and explore related information across omics layers. The Tools module provides utilities for downstream analysis. The Download module provides access to eight published high-quality genome assemblies and their annotation files, together with an index of sequencing data for rubber tree. The sequencing index contains 1,357 runs annotated with a genomic library source and 1,027 transcriptome sequencing runs. Of the transcriptome libraries collected, 383 were included in the expression analysis. The expression analysis in this study included 383 RNA-seq libraries. These functions allow researchers to retrieve, download, and analyze data according to their research needs (Fig. 4D-F).

## Discussion

In this study, we integrated multi-omics data and analysis tools for rubber tree research into HeveaDB V2 and provided a natural language query interface through *HeveaMind*. The powdery mildew case study illustrates how researchers can start with a specific biological question, locate relevant literature and transcriptome samples, compare gene expression between selected conditions, and use gene identifiers to retrieve functional annotations, expression profiles, and co-expression partners for candidate genes. The workflow also highlighted two limitations. Model training involves a trade-off between performance on domain-specific questions and general text modeling. The scope of analyses that the database can support depends on the completeness of public data and the reliability of links between records across databases.

### Trade-offs between domain adaptation and general language modeling

Answering questions about rubber tree research requires familiarity with domain terminology and the language used in the literature, as well as the ability to organize a response around a specific question. Continued pretraining (CPT) and supervised fine-tuning (SFT) addressed these two requirements, respectively. Most of the improvement in domain text modeling occurred during CPT, whereas most of the improvement in domain question answering (QA) occurred during SFT. Choosing a checkpoint for SFT therefore required weighing the additional gains from continued pretraining against changes in general text modeling performance.

Extending CPT from 1,500 to 2,024 steps reduced domain perplexity from 5.6062 to 5.5773, an additional improvement of approximately 0.5%. In the same evaluation, perplexity on general English text rose from 34.7895 to 35.5024. Relative to the base model, the increase grew from 7.06% to 9.26%. We therefore selected the step-1,500 checkpoint for SFT because it retained most of the improvement in domain text modeling with a smaller increase in general English perplexity. In a subsequent domain QA evaluation, the two CPT checkpoints achieved ROUGE-L scores of 0.2660 and 0.2661, respectively. The small reduction in domain perplexity from the additional pretraining steps was accompanied by little change in QA performance.

After SFT, the domain QA ROUGE-L score increased to 0.3327, while domain perplexity rose slightly relative to the checkpoint used to initialize fine-tuning. These measures capture different aspects of model performance. Perplexity measures how well the model predicts domain text, whereas ROUGE-L measures textual overlap between generated and reference answers. The improvement in domain QA supported the use of the final SFT model as the interface for specialist questions in *HeveaMind*, with higher perplexity on general English text as a cost of domain adaptation. Assessing whether the model accurately reports numerical values from the database and cites literature that supports its conclusions requires evaluating the retrieval and answer generation process directly.

### Incomplete public data limit integration across studies

In plant research, the information needed to link datasets for joint analysis is often missing even when individual datasets are public. Phenotypic measurements are typically recorded by germplasm accession, whereas sequencing data are archived by sample or sequencing run. If publications or repositories provide insufficient metadata to verify how these identifiers correspond, phenotype and resequencing records can be difficult to pair even when both are available. Similarly, many resequencing samples in population genetics studies are listed under sample IDs without publicly available cultivar names, which substantially limits their reuse.

Incomplete reporting of genome-wide association study (GWAS) results creates a further limitation. Most studies report only their most significant loci and candidate genes, leaving the full summary statistics unavailable. These partial results make it difficult to determine whether loci linked to candidate genes identified in other studies also reached significance. They also limit the ability to conduct a comprehensive meta-analysis of effect directions and association strengths across studies addressing the same biological question. As we expand HeveaDB V2, we will capture the links among germplasm accessions, phenotype records, and sequencing samples alongside the datasets themselves to support joint analyses across studies. HeveaDB V2 also provides a contact email for researchers who wish to share data and contribute to the database.

## Methods

### Collection and processing of rubber-related literature

To cover major findings in rubber research, we collected published studies in Chinese and English through June 2026, obtaining 31,285 PDF documents. We used MinerU to convert the PDFs into structured text while retaining titles, tables, and figure captions (Wang et al., 2024). Literature preprocessing consisted of duplicate detection, text cleaning, and format standardization. We identified duplicate records using normalized titles and metadata such as first author, publication year, and journal name, and consolidated duplicate versions. Text cleaning involved removing headers, footers, page numbers, recurring journal boilerplate, reference lists, and in-text citation markers. We also standardized character formats and whitespace and rejoined English words split by line breaks. Numerical values were preserved as written, without unit conversion or rounding. After preprocessing, each document was stored as a standardized record containing a document identifier, source information, metadata, and body text for model training and knowledge retrieval.

To support cross-lingual retrieval for questions in Chinese and English, we created a bilingual text resource from the original literature. English documents were translated into Chinese and Chinese documents into English, and the translations were stored in the corresponding language indexes. We performed translation using the DeepSeek V4 Flash API and checked the results for numerical consistency, preservation of technical identifiers, and the presence of characters in the target language. We retained all original documents so that each translation could be traced to its source.

### Text chunking and dataset splitting

We first divided the cleaned text at paragraph boundaries to preserve coherent passages wherever possible. For paragraphs exceeding 3,072 characters, we greedily grouped consecutive sentences into chunks of up to 3,072 characters. Individual sentences exceeding this limit were split using fixed windows of 3,072 characters, and fragments shorter than 20 characters were discarded. For each chunk, we recorded the text, source document identifier, language, and document type to support subsequent stratified sampling and error analysis.

Documents were processed in batches of 1,000 using eight parallel worker processes. To prevent chunks from the same document from appearing in both the training and validation sets, we split the corpus at the document level. We randomly shuffled the documents using a fixed seed of 42 and assigned 5% to the validation set. All chunks from a given document were assigned to the same split.

### Training and evaluation of HeveaMind

#### Continued pretraining on domain data

We used Qwen3.8-27B as the base model and adapted it to rubber tree research through continued pretraining (CPT) and supervised fine-tuning (SFT) (Qwen, 2026). The CPT training corpus comprised 333,815 text chunks drawn from the literature, cultivar records, and gene expression data. An additional 14,695 literature chunks were reserved for validation. We used LLaMA-Factory for training and ZeRO-3 for model parameter sharding (Rajbhandari et al., 2020; Zheng et al., 2024).

During CPT, we applied low-rank adaptation (LoRA) to all linear modules, with a rank of 64, an ɑ of 128, and a dropout rate of 0.05. We enabled sequence packing and set the maximum sequence length to 4,096 tokens. Training ran for one epoch with a learning rate of 2 × 10^−4^, a cosine learning rate schedule, a warm-up ratio of 3%, and an effective batch size of 32. We trained in bfloat16 (BF16) precision and used TF32 and FlashAttention-2 to accelerate computation. Training ran for 2,024 optimizer steps on four A800 GPUs with 80 GB of memory each and took approximately 61.0 h. After comparing checkpoints, we selected the checkpoint saved at step 1,500 to initialize SFT.

#### Supervised fine-tuning

After CPT, we merged the LoRA adapter into the model weights at step 1,500 and used the resulting CPT-1500 checkpoint to initialize SFT. The SFT dataset comprised 183,502 instruction-response pairs designed to train the model to interpret specialized research questions, structure its responses, and answer questions in the domain. We used LLaMA-Factory with thinking mode disabled, a maximum sequence length of 1,024 tokens, a learning rate of 1 × 10^−4^, and an effective batch size of 64. Training ran for one epoch, totaling 860 optimizer steps on four A800 GPUs with 80 GB of memory each, and took approximately 43.8 h. We logged training loss and saved checkpoints at different stages for subsequent evaluation and model selection.

#### Model evaluation and deployment

To assess how domain adaptation affected specialized and general capabilities, we compared the base model, the CPT model, and the model fine-tuned after CPT. We measured perplexity on rubber tree texts and general Chinese and English texts (Öncel et al., 2024), evaluated domain question answering with ROUGE-L (Lin, 2004), and assessed performance on MMLU and C-Eval (Hendrycks et al., 2020; Huang et al., 2023). Domain perplexity measured how well the models represented specialized text, and ROUGE-L measured textual overlap between generated responses and reference answers. General-text perplexity and the two benchmarks were used to assess changes in general language modeling and knowledge across the training stages.

After training, we merged the selected LoRA adapter into the model weights and exported the merged model as a Hugging Face checkpoint (Hu et al., 2022). We deployed the model using vLLM with a tensor parallelism degree of 2, a maximum model sequence length of 32,768 tokens, and a GPU memory utilization setting of 0.90 (Kwon et al., 2023). To improve inference throughput, we enabled speculative decoding with multi-token prediction (MTP) and set “num_speculative_tokens” to 1. The target model verifies the proposed tokens, allowing speculative decoding to increase generation throughput while preserving the target model’s sampling distribution (Leviathan et al., 2023).

### Construction of the retrieval-augmented generation system

#### Knowledge base and retrieval indexes

To help HeveaMind draw on external evidence when answering specialized questions, we built a knowledge retrieval system based on retrieval-augmented generation (RAG) (Lewis *et al*., 2020). The knowledge base contained documents on rubber tree research, genes, cultivars, transcriptome samples, and individual research topics. It also integrated structured data, including expression matrices, transcription factor networks, co-expression networks, gene associations, and functional annotations. We organized the records using standardized identifiers and metadata to support retrieval and queries across data types.

We stored the knowledge base in SQLite and used FTS5 for full-text indexing. We ranked the retrieved records by relevance using BM25 (Kamphuis et al., 2020). Before indexing, we tokenized Chinese texts with jieba. Gene identifiers and other terms written in Latin characters were kept in their original forms to support exact searches. To enable cross-lingual retrieval, we indexed original documents alongside their translations and selected retrieval paths based on the language of the question and the relevance of the retrieved results.

#### Retrieval and answer generation

When a user submits a question, the system selects a retrieval route based on its content and retrieves relevant information from the literature index or structured database tables. For literature questions, the system runs a full-text search and ranks and filters the retrieved passages by BM25 score. For questions about specific genes, samples, cultivars, or expression data, it queries the corresponding structured tables directly. The system combines results from different sources according to predefined rules to assemble the context for answer generation.

For questions that require multiple pieces of information, the system can use several retrieval routes and combine their results into a single context. To reduce the influence of irrelevant records, the system limits the inclusion of individual gene profiles when a question lacks an explicit gene identifier and checks the relevance of results after retrieval. When database records can directly answer a question, the system prioritizes a response based on those records. When an answer requires synthesizing evidence across documents or interpreting specialized information, HeveaMind receives both the user’s question and the retrieved evidence and generates a natural language response.

For generation, we used a temperature of 0.2, a top-p of 0.9, a repetition penalty of 1.15, and a maximum of 900 new tokens. For cross-lingual queries, the system checks whether the answer is in the language used by the user. If it is in a different language, the system attempts to regenerate the answer and translates it when necessary, checking that numerical values are preserved. The RAG system thus combines literature retrieval, structured database queries, and language model generation to support specialized question answering and research data retrieval.

### Multi-omics data processing and analysis

#### Transcriptome expression matrix and sample metadata

We included 383 published RNA-seq libraries from rubber tree, spanning different cultivars, tissues, and treatment conditions. Sample metadata were standardized by cultivar, tissue, and treatment. Raw reads were processed with fastp (v0.23.4) for quality control (Chen et al., 2018). The filtered reads were aligned to haplotype A (hapA) of the rubber tree telomere-to-telomere (T2T) genome using HISAT2 (v2.2.1) (Kim et al., 2019; Li *et al*., 2025a), and the alignments were sorted and indexed using SAMtools (v1.19) (Li et al., 2009).

We used featureCounts (v2.0.6) to quantify expression at the gene level (Liao et al., 2014). Using the effective gene lengths and count matrix, we first normalized counts by gene length as RPK = count / (gene length / 1,000). We then calculated transcripts per million (TPM) for each library as TPM = (RPK / ΣRPK) × 10^6^. This yielded a TPM matrix of 38,647 genes across 383 libraries. We took the arithmetic mean of the TPM values across replicates within each biological condition to obtain an expression matrix of 38,647 genes across 111 conditions.

#### Differential expression analysis

Using the TPM matrix for the 383 libraries, we performed all pairwise comparisons among the 111 biological conditions in Python using NumPy and SciPy (Harris et al., 2020; Virtanen et al., 2020), for a total of 6,105 comparisons. We tested for statistical significance in the 3,240 comparisons in which both groups had at least two biological replicates. For the remaining 2,865 comparisons, we calculated log_2_fold change (log_2_FC) only and recorded the P values and false discovery rates (FDRs) as NA.

In the batch analysis, we tested log_2_(TPM + 1) values and calculated log ₂ FC as the difference between group means on the transformed scale. For comparisons requested through HeveaMind, we retained genes with a mean TPM ≥ 1 in at least one of the two groups and tested the untransformed TPM values of individual replicates. We calculated fold change as log_2_FC = log_2_[(mean TPM in the target group + 0.01) / (mean TPM in the reference group + 0.01)]. Both workflows used two-sided Welch’s t-tests (West, 2021). For each comparison, we applied the Benjamini-Hochberg procedure to all valid P values and classified genes as significantly differentially expressed when |log_2_FC| ≥ 1 and FDR < 0.05 (Benjamini and Hochberg, 1995).

#### Construction of gene co-expression networks

We constructed gene co-expression networks from the library-level TPM matrix for the 383 RNA-seq libraries. For the Pearson correlation network, we retained genes with a mean TPM ≥ 1 and selected the 10,000 genes with the highest expression variance. We calculated Pearson’s correlation coefficient (r) for each gene pair and assessed its significance using the Fisher z transformation (Medrano et al., 2024), with z = arctanh(|r|) × √(n - 3), where n is the number of sequencing libraries. We retained pairs with |r| > 0.7 and P < 0.05, yielding an unweighted co-expression network with 526,625 edges.

For the mutual information (MI) network, we retained genes with TPM > 1 in at least 80% of the libraries and selected the 5,000 genes with the highest expression variance. We first identified 131,408 candidate pairs with |r| > 0.7. We then divided each gene’s TPM values into 10 equal-width bins and calculated MI for each candidate pair. We used the 20th percentile of positive MI values as the threshold and retained pairs with MI strictly above it, yielding 105,126 edges. To support queries for individual genes, we separately ranked co-expression partners by decreasing |r| and retained up to 30 partners per gene with |r| ≥ 0.5. We visualized the networks in Cytoscape (v3.10.2) (Shannon et al., 2003). These co-expression relationships describe correlations in expression profiles. Establishing physical interactions or causal regulation requires independent evidence.

#### Construction of the transcription factor network

Using protein domain information and the transcription factor classification criteria of PlantTFDB, we identified 5,107 candidate transcription factor genes (Jin et al., 2017). Of the 5,000 highly variable genes included in the network analysis, 583 were classified as candidate transcription factors. We standardized the expression matrix for the 383 libraries using z-scores, calculated Pearson’s r between each transcription factor and its candidate targets, and assessed significance using the Fisher z transformation (Medrano *et al*., 2024). We retained 74,181 candidate associations with |r| > 0.6 and P < 0.05. After removing 583 self-loops in which the transcription factor and candidate target were the same gene, the network contained 73,598 directed edges. We visualized it in Cytoscape (v3.10.2) (Shannon *et al*., 2003). Edges were oriented from transcription factors to candidate targets according to their assigned roles. Establishing direct binding or causal regulation requires independent evidence.

## Data availability

The HeveaDB V2 and *HeveaMind* are publicly accessible at http://hevea.catas.cn/.

## Acknowledgments

This research was financially supported by the Central Public-interest Scientific Institution Basal Research Fund(NO.1630022026033), the Project of State Key Laboratory of Tropical Crop Breeding (NO. SKLTCBYWF202601).

## Author contributions

H.C. designed the project and collected the raw data for germplasm, transcriptome, and genome. H.C. and Y.F.Z. designed the AI platform. H.C., J.G., and C.C.L. collected literature materials for AI training. C.C.L., D.X., and X.W. performed the multi-omics data curation and the comparative genomic and evolutionary analysis of rubber-producing genes. C.C.L., X.S., and T.H. developed the large language model (*HeveaMind*), including model training, fine-tuning, and performance evaluation. C.C.L. wrote the manuscript with contributions from H.C. and Y.F.Z. All authors read and approved the final manuscript.

